# Recognition of MGAT5-dependent glycan structures on target cells is required for antibody-enhanced trogocytosis and infection enhancement by anti-HIV broadly neutralizing antibodies

**DOI:** 10.64898/2026.12.07.771838

**Authors:** Hsiu-Hui Yang, Evelyn Fessler, David Peterhoff, Hong-Ru Chen, Lena Langer, Valeria C. J. Hackemann, Madeleine Gapp, Andreas Humpe, Maximilian Muenchhoff, Hanna-Mari Baldauf, Ralf Wagner, Manuel Albanese, Lucas Jae, Oliver T. Keppler, Oliver T. Fackler

**Affiliations:** Max von Pettenkofer Institute and Gene Center, Virology, National Reference Center for Retroviruses, Faculty of Medicine, LMU München, Munich, Germany; Department of Infectious Diseases, Integrative Virology, University Hospital Heidelberg, Heidelberg, Germany; Gene Center and Department of Biochemistry, Ludwig-Maximilians-Universität München, Munich, Germany; Institute of Medical Microbiology and Hygiene, University of Regensburg, Regensburg, Germany; Institute of Clinical Microbiology and Hygiene, University Hospital Regensburg, Regensburg, Germany; Department of Transfusion Medicine, Cell Therapeutics, and Hemostaseology, Department of Anesthesiology, University Hospital Munich, Munich, Germany; German Center for Infection Research (DZIF), Partner Site München, München, Germany; National Institute of Molecular Genetics, Milan, Italy; Department for Clinical Sciences and Community Health (DISCCO) (DoE 2023-2027), University of Milan, Milan, Italy; German Center for Infection Research (DZIF), Partner Site Heidelberg, Heidelberg, Germany; SynthImmune Cluster of Excellence, Heidelberg University, Heidelberg, Germany

## Abstract

Vaccine strategies to control infections with pathogenic viruses such as HIV-1 aim at eliciting broadly neutralizing antibodies (bNAbs) for virion neutralization and opsonization of infected cells. We previously uncovered that in addition to their antiviral effects, autoantibodies from HIV-1-infected individuals can also support HIV-1 spread by promoting the transfer of cell membrane patches between immune cells via an unconventional trogocytosis mechanism to render resting CD4 T cells more susceptible for HIV infection. This membrane transfer requires antibodies to interact with their Fc portion with the Fcγ receptor CD32 on the donor cell and to recognize target cells with their Fab portions despite the lack of exposure of the antibody-specific antigen. Here, we identify a specific subset of HIV-specific bNAbs, including bNAb PGT151, with the ability to trigger trogocytosis. We find that high trogocytosis efficacy is associated with efficient binding to target cells. A genome-wide screening identifies enzymes of the glycosylation pathway as essential components for target cell binding. Pharmacological inhibition confirms the central role of glycosylation for target cell antibody binding, and gene editing studies identify the N-glycosylation enzyme Alpha-1,6-mannosylglycoprotein 6-beta-N-acetylglucosaminyltransferase A (MGAT5) as a key regulator of this process. Importantly, depletion of MGAT5 in target cells not only attenuates antibody binding but also reduces trogocytosis and its enhancement of chemotaxis and HIV-1 infection. Consistently, trogocytosis-inducing anti-HIV-1 bNAbs recognize glycosylated epitopes. These results identify MGAT5-mediated cell-surface N-glycosylation as a key structure recognized by trogocytosis-competent anti-HIV bNAbs, thereby promoting inter-immune-cell exchange of membrane patches.

## Introduction

Antibodies are mounted in response to viral infection to control and ideally eliminate infection in concert with additional effector mechanisms of innate and adaptive immunity. They exert antiviral activity by directly neutralizing viral particles and reducing their infectivity, while also promoting the clearance of virions and infected cells through Fc-dependent effector mechanisms, including opsonization and phagocytosis (1). While these effector functions require antigen-specific interactions of the two Fab portions of the antibody, the unique constant region (Fc) also drives effector functions by binding to the surface of, e.g., Natural Killer (NK) cells, thereby promoting their activation and priming their cytolytic activity towards target cells recognized by antigen-specific interactions (2). In the case of HIV-1, several major barriers hinder the development of broadly neutralizing antibody responses. These include limited accessibility of conserved epitopes due to extensive glycosylation and the structural architecture of the viral envelope glycoprotein, high viral genetic diversity, and the low frequency of B-cell precursors capable of giving rise to such antibodies (3, 4). Such broadly neutralizing antibodies (bNAbs) arise only in a subset of HIV-1-infected individuals where they suppress viremia (5, 6), an effect that can be mirrored by bNAb-mediated therapy and is associated with the maintenance of long-term CD8 T cell immunity, as well as elimination of infected lymphocytes (7, 8). As a result, significant efforts have focused on optimizing bNAb delivery and persistence to achieve sustained antiviral efficacy *in vivo* (9, 10).

We recently identified that antibodies in the sera of people living with HIV (PLWH) can promote the transfer of membrane fragments from donor to recipient cells (11). Transferred membrane fragments insert into the target cell plasma membrane in the original topology, and cargo proteins incorporated in these membrane patches, such as chemokine receptors, are biologically active in target cells and confer, e.g., new chemotactic properties (Fig. 1A). Transfer requires cell-cell contact and occurs via highly dynamic long-range cell protrusions. Since these properties are reminiscent of trogocytic membrane exchange but differ in architecture and directionality from previously described processes (12–14), we refer to it as unconventional antibody-induced long-range trogocytosis. Mechanistic dissection has established that antibody enhancement of this process requires binding of the Fc antibody portion to the Fcγ receptor CD32 on the donor cell (Fig. 1A i), and CD32 itself represents a cargo of transferred membrane patches (Fig. 1A ii). Transfer also requires recognition of unidentified structures on the target cell surface by the Fab portions of the antibody (Fig. 1A iii), which leads to deposition of the transferred membrane patch and subsequently triggers the lateral recruitment of target cell surface receptors (Fig.1A iv) (11).

**Fig 1.**
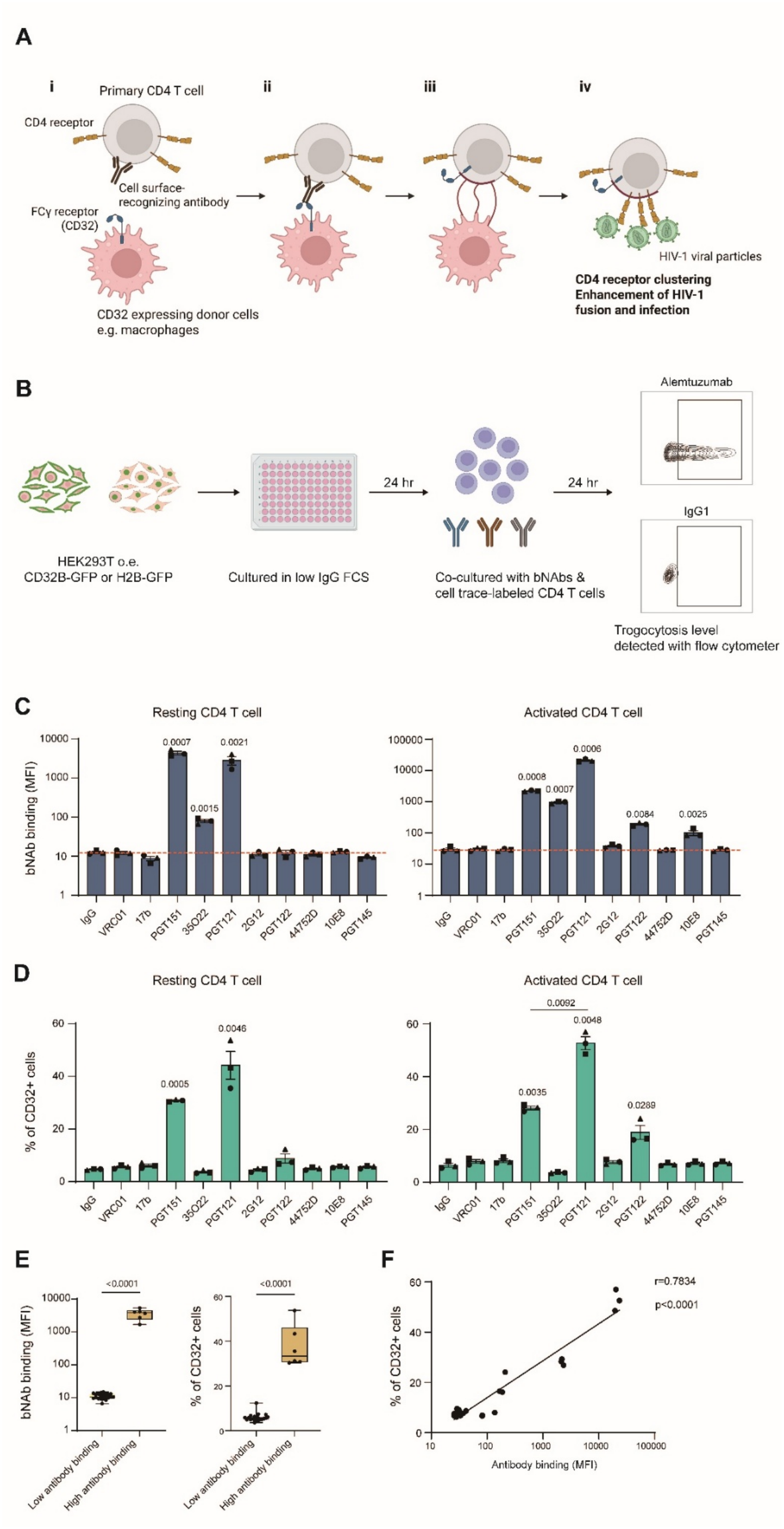
Trogocytosis levels positively correlate with the binding of broadly neutralizing antibodies (bNAbs). (A) Schematic of trogocytosis-promoted HIV-1 infection. (B) Schematic overview of the experimental workflow for observing trogocytosis. The illustration was created with BioRender.com. (C) Binding of bNAbs to uninfected resting CD4 T cells (left) and activated CD4 T cells (right). Data are presented as mean ± SEM; n = 3 independent donors. Individual symbols represent different donors. P-values were calculated using a paired-ratio t-test. (D) Percentage of GFP-positive target cells among resting (left) and activated (right) CD4 T cells after 1 day of co-culture with bNAbs and HEK293T cells overexpressing CD32-GFP or H2B-GFP. Data are presented as mean ± SEM; n = 3 independent donors. Individual symbols represent different donors. P-values were calculated using a paired-ratio t-test. (E) Correlation analysis between bNAb binding and trogocytosis levels in resting CD4 T cells. bNAbs were grouped by binding capacity: high (PGT151, PGT121) and low (VRC01, 35O22, 2G12, PGT122, 10E8, 447-52D, PGT145, 17b). Trogocytosis data were grouped accordingly. P-values were calculated using the Mann–Whitney test (left) and Welch’s t-test (right). (F) Nonparametric Spearman correlation between bNAb binding and trogocytosis levels in activated CD4 T cells. o.e.: overexpression; MFI: mean fluorescent intensity.

While the mechanisms of cargo selection and transfer, as well as of target cell recognition, remain to be established, we unexpectedly found that CD32-antibody-induced trogocytosis of membrane patches from monocyte-derived macrophages to resting CD4 T cells increases the permissiveness of these target cells for productive HIV-1 infection (11). Since HIV-1 replication in resting CD4 T cells, the most abundant target cell, is prevented by several potent blocks, including reverse transcription and viral gene expression, T cell activation is typically required to promote these post-entry steps of the viral life cycle and drive virus replication. In the case of CD32-antibody-induced enhancement of permissiveness, the lateral recruitment of the viral binding receptor CD4 into these membrane patches was sufficient to facilitate viral fusion and subsequent replication steps without altering the cell activation state. CD32-autoantibody-mediated trogocytosis, therefore, emerges as an additional mechanism by which HIV can overcome barriers to productive infection in resting CD4 T cells. Moreover, resting CD4 T cells constitute most of the latent HIV reservoir, in which the provirus persists in a transcriptionally silenced state and evades immune recognition or therapeutic elimination, but can be reactivated upon cellular stimulation. Collectively, CD32-antibody trogocytosis could act as an important regulator of latent reservoir establishment and maintenance.

In this study, we aimed to address one of the key open mechanistic questions regarding CD32-autoantibody-mediated trogocytosis: how do the antibodies that drive this process recognize target cells? By combining genome-wide screening with pharmacological and genetic perturbations, we identified MGAT5-dependent N-glycosylation as a critical determinant of antibody recognition on target cells.

## Results

### Target cell surface binding of HIV-1 bNAbs is linked to trogocytosis

We previously reported that PLWH sera bound to uninfected target cells and enhanced CD32-mediated trogocytosis. Such binding in the absence of a specific antigen was also observed with the bNAb PGT151 (11). To assess if target cell binding of PGT151 also drives trogocytosis and whether enhancement CD32-mediated trogocytosis is a conserved property of anti-HIV bNAbs, we used our established co-culture system of GFP-tagged Fcγ receptor CD32B-overexpressing effector HEK293T cells (donor cell) with activated and resting primary human CD4 T cells (target cell) to evaluate surface binding and trogocytosis induction for ten monoclonal bNAbs (Fig. 1B). Antibody binding to CD4 T cells was assessed by detection of surface-bound antibodies by flow cytometry, and trogocytic transfer was quantified by measuring the quantity of CD4 T cells that acquired GFP-tagged CD32B (Figure S1). With this assay, we screened a panel of bNAbs that target diverse epitopes on the HIV-1 envelope, including the CD4 binding site (VRC01, 17b), the gp120/gp41 glycan interface (PGT151, 35O22), the gp120 V3-glycan patch (PGT121, PGT122, 2G12), the gp120 V3 loop (447-52D), the membrane-proximal external region (MPER; 10E8), and the gp120 V2 apex (PGT145).

Out of the 10 bNAbs tested, PGT151, PGT121, and PGT122 bound to both resting and activated uninfected CD4 T cells (Fig. 1C), consistent with previously reported findings (15). This binding activity to target cells was paralleled by a significant increase in antibody-mediated trogocytosis (Fig. 1D). A strong positive correlation between the percentage of GFP-positive recipient cells and bNAb-binding intensity was observed for both resting and activated CD4 T cells (Fig. 1E, F). Our results suggest a direct mechanistic link between bNAb surface engagement and subsequent transfer of membrane proteins.

### Genome-wide perturbation screening identifies key pathways and regulators of PGT151 binding to trogocytosis target cells

To identify molecular patterns that mediate the high-level antigen-independent binding of PGT151 to trogocytosis target cells, we leveraged the haploid genetic screening platform in HAP1 cells (Fig. 2A) (16, 17). The haploid nature of HAP1 cells enables direct loss-of-function phenotypes to be identified upon single-allele disruption, thereby facilitating unbiased and efficient identification of genes required for PGT151 binding. Using gene-trap retroviral perturbation of host gene expression and monitoring changes in antibody binding, we aimed to uncover pathways and specific genes that positively regulate PGT151 binding, including modulators of target structure availability or presentation. The screen identified 614 positive and 246 negative regulators of PGT151 binding using a significance threshold of p < 0.05 and a MutRatio cutoff of either < 0.5 or > 2 (Fig. 2B, Table S1).

**Fig 2.**
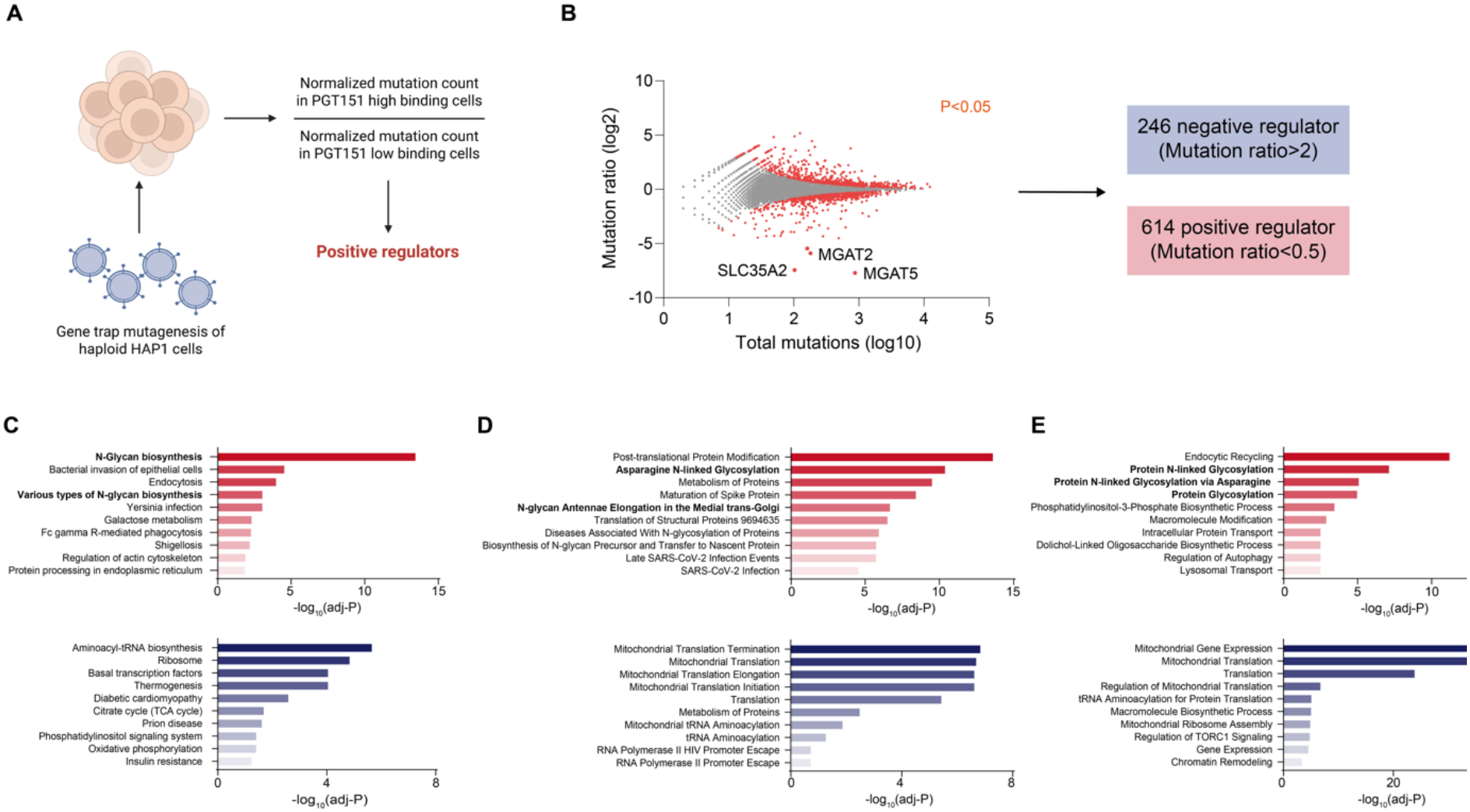
Genome-wide perturbation profiling identifies regulatory pathways and key regulators of the binding of monoclonal bNAb PGT151 to target cell surfaces. (A) Schematic overview of the experimental workflow for screening. (B) Genetic screening reveals both positive and negative regulators that modulate PGT151 binding to target cells. P-values were calculated using a two-sided Fisher’s exact test with Benjamini–Hochberg FDR correction. The illustration was created with BioRender.com. (C-E) Pathway enrichment analyses, including KEGG pathways (C), Reactome pathways (D), and GO biological processes (E), highlight the critical role of the N-glycosylation pathway in regulating PGT151 binding. All analyses were conducted using the Enrichr platform (18–20).

Notably, among the top 30 candidate genes identified by screening, only two encoded cell-surface proteins: integrin beta-1 (ITGβ1) and integrin alpha-5 (ITGα5). However, neither a single nor a combined knockout (KO) of these two genes significantly affected PGT151 binding (Fig. S2A-C). We therefore focused on identifying regulatory pathways that could govern PGT151 binding to target cells and performed pathway enrichment analyses on lists of positive and negative regulators identified from the screen (18–20). Consistent enrichment of N-glycosylation-related pathways among positive regulators of PGT151 binding was observed across three independent databases, including Kyoto Encyclopedia of Genes and Genomes (KEGG), Reactome, and Gene Ontology (GO) Biological Processes, highlighting post-translational N-glycan modification as a potential key determinant of bNAb binding (Fig. 2C-E). In contrast, the negatively regulating hits showed strong enrichment for translation-related processes, suggesting that the reduced binding of PGT151 may reflect global alterations in cellular status rather than a specific modulation of antibody binding. Importantly, the trogocytosis-inducing bNAbs PGT151, PGT121, and PGT122 (Fig. 1B) recognize different epitopes in HIV-1 Env but share the feature of glycan recognition in epitope binding. Collectively, these findings strongly suggested that post-translational N-glycan modifications are key determinants for the binding of trogocytosis-inducing bNAbs to target cells.

### Glycosylation inhibitors significantly reduce PGT151 binding in primary CD4 T cells

To test the involvement of glycosylation, we treated both resting and activated CD4 T cells with the glycosylation inhibitors Swainsonine or Kifunensine, which selectively inhibit α-mannosidase II or α-mannosidase I in the secretory protein pathway and therefore interfere with the complex glycosylation of cell surface proteins (Fig. 3A) (21, 22). Following 3 days of inhibitor treatment, surface glycan composition was evaluated using a panel of lectins with distinct glycan specificities: Concanavalin A (ConA), which recognizes α-mannose and α-glucose; Galanthus nivalis lectin (GNL), which preferentially recognizes terminal α1,3-linked mannose; and Narcissus pseudonarcissus lectin (NPL), which preferentially recognizes α1,6-linked mannose (23–25). As expected from the inhibition of α-mannosidase I and II and the resulting accumulation of high-mannose glycans, all lectins showed significantly increased binding following inhibitor treatment in both resting (Fig. 3D) and activated (Fig. 3E) CD4 T cells. Notably, GNL binding increased by 12.2- and 8.2-fold following Swainsonine and Kifunensine treatment, respectively, in resting CD4 T cells, and by 16.7- and 12.8-fold, respectively, in activated CD4 T cells. Conversely, binding of Wheat Germ Agglutinin (WGA), which detects N-acetylglucosamine, and Ricinus communis agglutinin I (RCA-I), which binds galactose, was reduced (Fig. S4A, B), suggesting a decrease in complex-type glycan structures at the glycan termini. Importantly, both inhibitors significantly reduced PGT151 surface binding to resting (Fig. 3B) and activated (Fig. 3E) CD4 T cells in a concentration-dependent manner. At the highest concentrations tested, Swainsonine reduced PGT151 binding by 82% in resting and 87% in activated CD4 T cells, while Kifunensine reduced binding by 63% and 85%, respectively.

**Fig 3.**
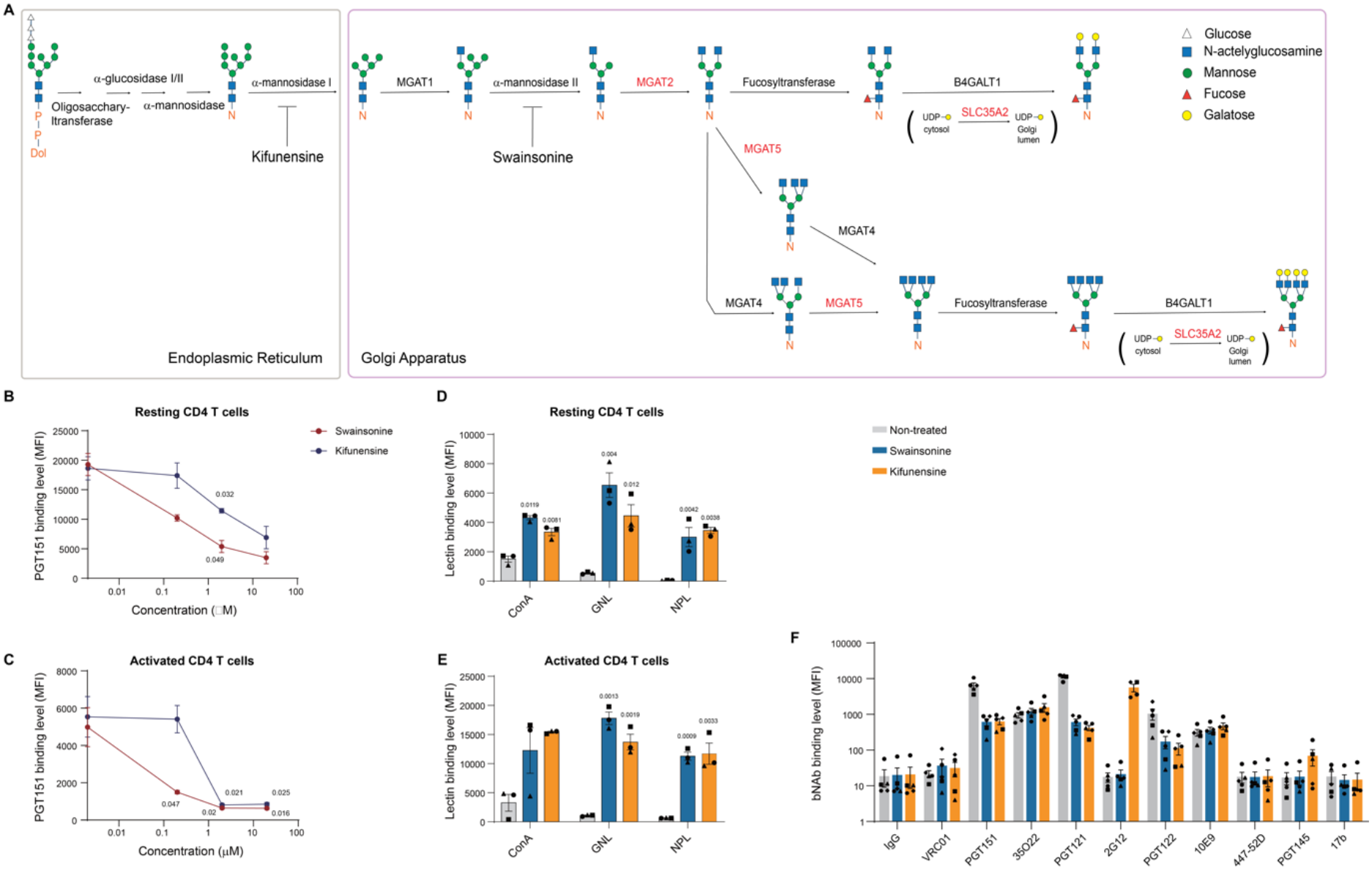
Inhibition of the N-glycosylation pathway reduces PGT151 binding. (A) Schematic representation of the N-glycosylation pathway. The targets of two inhibitors, Swainsonine and Kifunensine, and the functions of key regulatory genes are indicated. (B-C) Dose-dependent effects of Swainsonine and Kifunensine on PGT151 binding to uninfected and activated CD4 T cells. Treatment concentrations: 0, 0.2, 2, and 20 μM. Data are presented as mean ± SEM; n = 3 independent donors. P-values between non-treated and treated groups were calculated using a paired-ratio t-test. (D-E) Surface staining of resting and activated CD4 T cells using different lectins that bind to mannose structures. Data are presented as mean ± SEM; n = 3 independent donors. Individual symbols represent different donors. P-values were calculated by comparing inhibitor-treated and non-treated groups using a paired-ratio t-test. (F) Glycosylation inhibitors differentially modulate the binding of multiple broadly neutralizing antibodies (bNAbs) to CD4 T cells. Data are presented as mean ± SEM (n = 5 independent donors), with individual symbols indicating distinct donors. Statistical significance was assessed using a paired ratio t-test comparing inhibitor-treated and untreated conditions. ConA: Concanavalin A; GNL: Galanthus Nivalis Lectin; NPL: Narcissus Pseudonarcissus Lectin; MFI: mean fluorescent intensity.

We next assessed whether other bNAbs exhibited similar sensitivity to glycan perturbation (Fig. 3F). To this end, we evaluated the binding of the same panel of 10 bNAbs used in Fig. 1B. Consistent with the effects observed for PGT151, treatment with inhibitors reduced the binding of PGT121 and PGT122 by 95% and 85% in activated CD4 T cells, indicating that proper glycan maturation is required for optimal recognition by these glycan-dependent antibodies. Inhibitor treatment had no effect on residual target cell binding by the other bNAbs tested. We also attempted to assess the functional consequences of this inhibitor-mediated glycan perturbation on antibody-enhanced trogocytosis. However, inhibitor treatment impaired basal trogocytosis activity (not shown), thereby precluding analysis of its effect on antibody-mediated trogocytosis. Together, these findings highlight the importance of glycan composition and maturation state in shaping the accessibility of bNAbs to the uninfected cell surface.

### Gene knockouts reveal N-glycosylation pathway components that determine PGT151 surface recognition

Based on the identification of a general role for N-glycosylation in the target cell binding of PGT151, we next sought to identify the molecular players that govern this regulation and to generate specific tools to assess their functional relevance to antibody-enhanced trogocytosis. Several top candidate genes identified in the HAP1 cell screening encode key enzymes involved in the N-glycosylation pathway (Fig. 2B), including UDP-galactose translocator (SLC35A2), a transporter of UDP-galactose located on the Golgi apparatus, alpha-1,6-mannosyl-glycoprotein 2-beta-N-acetylglucosaminyltransferase (MGAT2), and alpha-1,6-mannosylglycoprotein 6-beta-N-acetylglucosaminyltransferase A (MGAT5). MGAT2 and MGAT5 catalyze sequential branching steps during the maturation of complex-type N-glycans in the medial and trans-Golgi, respectively, thereby determining the degree of N-glycan branching and structural complexity (26, 27) (see Fig. 3A for the detailed roles of these enzymes in glycan biosynthesis).

To validate the specific role of these enzymes in PGT151 target cell binding, we performed efficient CRISPR-Cas9-mediated KO of *MGAT5*, *SLC35A2*, and *MGAT2* in resting CD4 T cells and analyzed them or stimulated them to assess activated CD4 T cells. Genetic disruption of the selected genes didn’t affect surface expression of CD3, CD4, CD25, and CD44 or proliferation of CD4 T cells (Fig. S3A-B). In resting CD4 T cells, KO of *SLC35A2 or MGAT2,* individually or in combination, had no effect on PGT151 binding. In contrast, *MGAT5* knockout reduced PGT151 binding by 82% compared with control cells, indicating that MGAT5 is essential for efficient PGT151 binding (Fig. 4A), and this effect was not further increased by adding *SLC35A2* and/or *MGAT2* KOs. In activated CD4 T cells (Fig. 4B), KO of *SLC35A2*, *MGAT2*, or *MGAT5* reduced PGT151 binding by 71%, 70%, and 88%, respectively, with the strongest reduction again observed upon *MGAT5* KO. The essential role of MGAT5 for PGT151 binding was also observed by microscopy (Fig. S5). In myeloid target cells, *MGAT5* KO reduced PGT151 binding by 92%, 90%, and 92% in monocyte-derived macrophages (MDMs), Langerhans cells (mo-LCs), and dendritic cells (mo-DCs). MGAT5 thus acts as a key determinant of PGT151 binding across different myeloid cell types. (Fig. 4C-E). Interestingly, lectin staining on activated CD4 T cells indicated that *MGAT5* KO induced milder alterations in the overall surface mannose and N-acetylglucosamine profile compared to other KOs (Fig. 4F). Examining the impact of *SLC35A2*, *MGAT2*, and *MGAT5* KOs in activated CD4 T cells on the binding of different bNAbs revealed that *MGAT5* KO selectively suppressed the binding of PGT151. In contrast, *SLC35A2* KO led to a broader reduction, affecting not only PGT151 but also PGT121 and PGT122 (Fig. 4G). These results demonstrate that MGAT5 plays a dominant role in regulating glycan-dependent recognition of a broad range of target cells by PGT151 and suggest that relatively subtle glycan changes mediated by distinct glycosylation regulators differentially influence bNAb recognition, potentially by modulating the glycan composition or architecture of target structures.

**Fig. 4.**
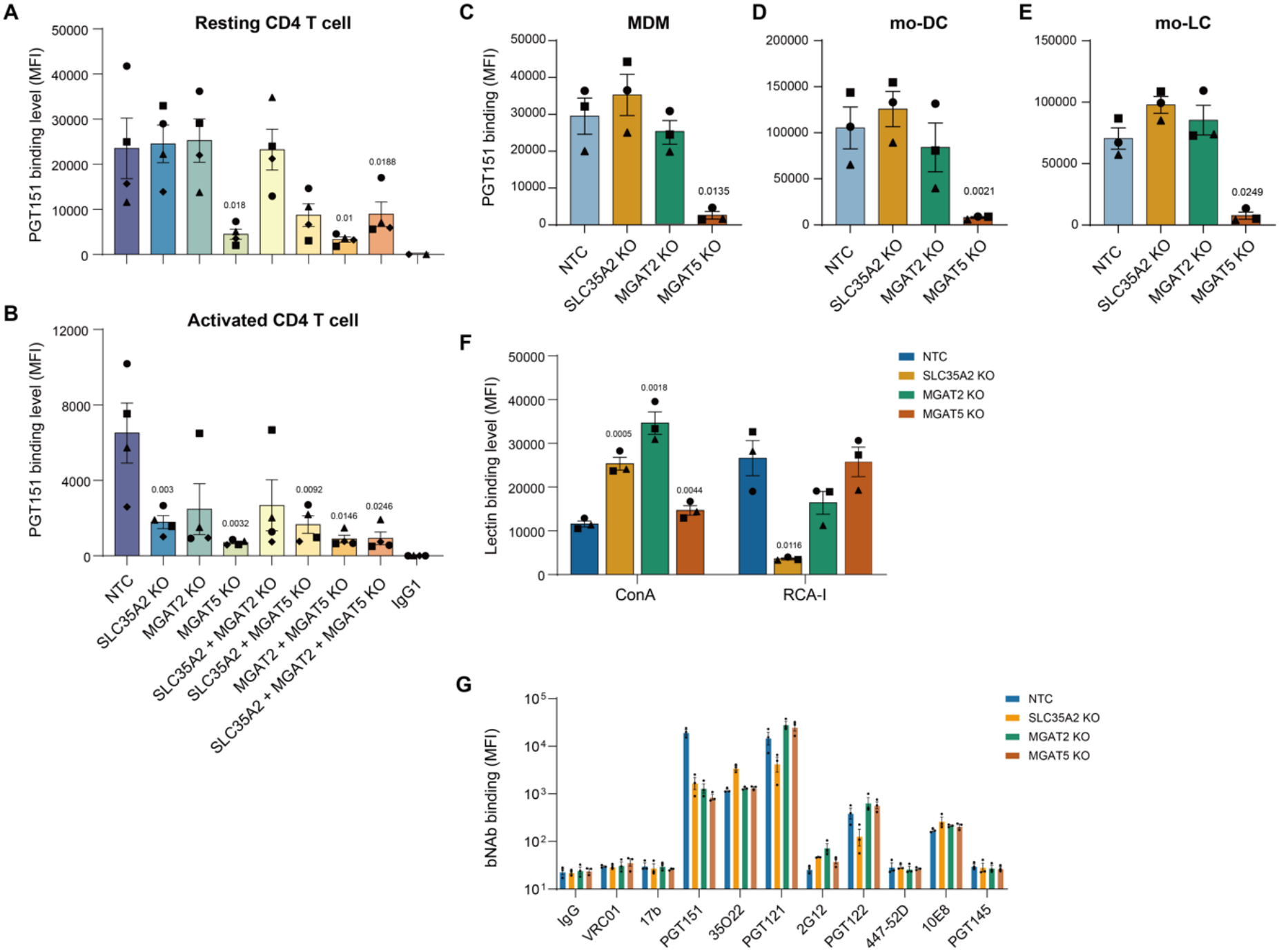
Gene knockout of screening-identified candidates reduces PGT151 binding. (A-B) PGT151 binding levels of single, double, and triple knockouts of the regulatory genes *SLC35A2*, *MGAT2*, and *MGAT5* in uninfected resting and activated CD4 T cells. Data are presented as mean ± SEM; n = 4 independent donors. Individual symbols represent different donors. P values were determined by comparing KO and NTC with a paired-ratio t-test. (C-E) PGT151 surface binding levels in *SLC35A2*, *MGAT2*, and *MGAT5* knockout monocyte-derived macrophages (MDMs), monocyte-derived dendritic cells (mo-DCs), and monocyte-derived Langerhans cells (mo-LCs). Data are presented as mean ± SEM; n = 3 independent donors. Individual symbols represent distinct donors. P-values between the NTC and KO groups were calculated using a paired ratio t-test. NTC: non-targeting control; MFI: mean fluorescent intensity. (F) Surface staining using different lectins that bind to mannose (ConA) or N-acetylgalactosamine (RCA-I) structures. Data are presented as mean ± SEM; n = 3. Individual symbols represent different donors. P values were determined by comparing KO and NTC with a paired-ratio t-test. (G) Summary of the effects of regulatory gene knockouts on bNAb binding. Data are presented as mean ± SEM; n = 3. Individual symbols represent different donors.

### MGAT5 is essential for PGT151-mediated trogocytosis and associated increase in resting T cell chemotaxis and HIV-1 infection

We next investigated the consequences of MGAT5 depletion for bNAb-mediated trogocytosis. Non-targeting control (NTC) and *MGAT5* KO CD4 T cells were used as target cells in our trogocytosis assay (Fig. 1B), in which the transfer of the nuclear protein histone H2B defines the baseline for nonspecific, trogocytosis-independent protein transfer to target cells. *MGAT5* KO significantly reduced PGT151-mediated trogocytosis by 45% in resting and 55% in activated CD4 T cells (Fig. 5A, B), where MGAT5 depletion reduced trogocytosis to the level of the antibody-independent background activity observed with the IgG control (Fig. 5B). To assess the functional consequences of reduced PGT151 binding and trogocytosis upon *MGAT5* KO, we examined the chemotactic response of recipient resting CD4 T cells toward CCL5 following co-culture with HEK293T cells co-expressing CD32B and CCR5. While migration toward CCL5 in the absence of trogocytosis-mediated CCR5 acquisition (i.e., following co-culture with HEK293T cells co-expressing H2B-GFP and CCR5) was unaffected by *MGAT5* KO (Fig. S6A), *MGAT5* KO cells exhibited significantly reduced chemotactic migration toward CCL5 compared with control cells (Fig. 5C). Finally, we determined whether *MGAT5* KO is essential for the enhancement of HIV-1 infection of resting CD4 T cells by CD32-mediated trogocytosis. To this end, NTC and *MGAT5* KO resting CD4 T cells were subjected to PGT151-mediated trogocytosis and subsequently infected with HIV-1. In four of the five donors tested, lower infection rates were observed in MGAT5 KO cells compared to control cells, resulting in a significant overall decrease in infection. Since *MGAT5* KO did not alter the permissivity of activated CD4 T cells for HIV-1 infection without prior submission to trogocytosis (Fig. S6B), these lower levels of HIV-1 infection likely reflect the reduced trogocytosis activity observed in these cells (Fig. S6C). Our findings suggest that MGAT5-dependent glycan structures not only govern antibody binding and subsequent membrane transfer but also influence the functional consequences of trogocytosis in recipient resting CD4 T cells in chemotaxis and HIV-1 infection.

**Fig 5.**
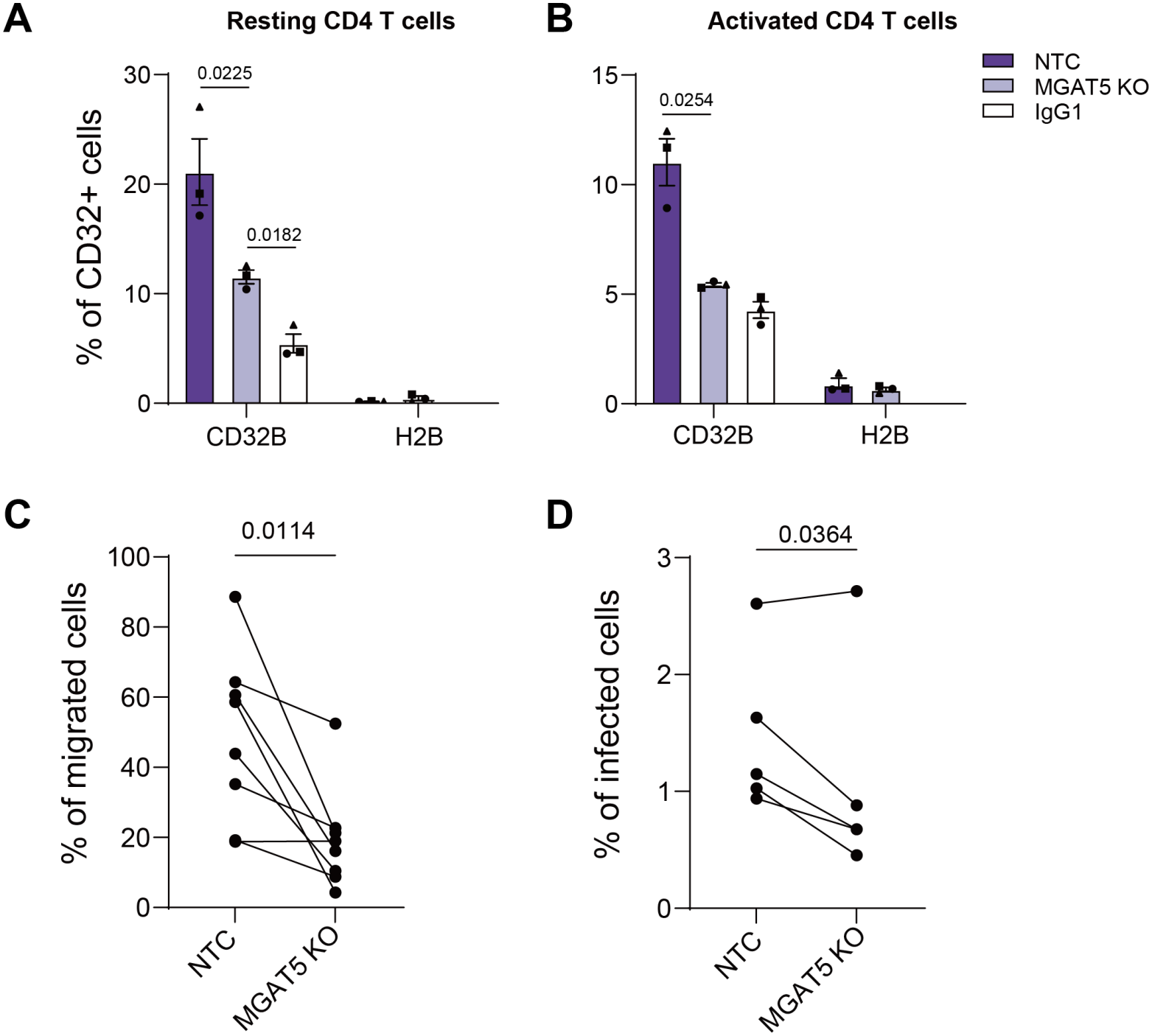
*MGAT5* knockout attenuates antibody-mediated trogocytosis and its downstream functional consequences in CD4 T cells. (A) Resting and (B) activated CD4 T cells were co-cultured for 24 hours with HEK293T cells transiently expressing CD32B-GFP or H2B-GFP together with PGT151, 7 days after *MGAT5* knockout. The percentage of GFP-positive target cells is shown. Data are presented as mean ± SEM; n = 3. Individual symbols represent different donors. P-values were calculated using a paired ratio t-test. (C) Chemotactic migration of NTC and *MGAT5* KO resting CD4 T cells toward CCL5 following co-culture with HEK293T cells co-expressing CD32B and CCR5 in the presence of PGT151. (D) Susceptibility of NTC and *MGAT5* KO resting CD4 T cells to HIV-1 infection following trogocytosis. The percentages of HIV-1-infected CD4 T cells are shown. Individual symbols represent different donors. P-values were calculated using a paired ratio t-test comparing NTC and *MGAT5* KO cells. NTC: non-targeting control.

## Discussion

Building on our earlier discovery that autoantibodies from PLWH can drive Fc-receptor-dependent transfer of membrane patches between immune cells, this study aimed to identify how trogocytosis-inducing antibodies recognize target cells for membrane patch transfer. We show that this activity extends to a subset of glycan-binding HIV-specific bNAbs, exemplified by PGT151, whose capacity to trigger trogocytosis tracks closely with their ability to bind target cells. An unbiased genetic screen and pharmacological validation converge on the N-glycan branching enzyme MGAT5 as a central host factor governing this recognition event. Loss of MGAT5 diminishes antibody binding, blunts trogocytosis, and, consistent with the biological relevance of this pathway, attenuates the downstream functional consequences of trogocytosis, such as receptor-driven chemotaxis. Our study thus identifies target-cell N-glycosylation as a previously unrecognized determinant of antibody-induced, CD32-dependent trogocytosis, thereby linking a defined glycosylation pathway to both the initiating recognition step and its functional output. Together, these findings reveal an unconventional mode of antibody-mediated target cell recognition in which the intrinsic glycosylation landscape of uninfected cells, rather than the presence of a cognate viral antigen, governs their participation in Fc receptor-dependent intercellular membrane exchange. This expands the conceptual framework for antibody effector functions and highlights target-cell glycosylation as an additional determinant of the biological activities of protective and therapeutic antibodies.

Mechanistically, our findings support a model in which the N-glycosylation landscape of uninfected target cells provides a molecular basis for antibody recognition, thereby fulfilling a functional role analogous to that of cognate antigen recognition in conventional antibody-mediated effector mechanisms (2). The pronounced dependence of PGT151 binding on MGAT5 implicates β1,6-branched complex N-glycans, or the higher order cell surface organization supported by these structures, as key determinants of this recognition process. Interestingly, individual trogocytosis-inducing bNAbs exhibited distinct dependencies on components of the N-glycosylation machinery. Whereas PGT151 binding was particularly sensitive to MGAT5 deficiency, the binding of other glycan-reactive bNAbs was also influenced by SLC35A2 and/or MGAT2. These differential dependencies suggest that, rather than reflecting a uniform mode of glycan-mediated attachment, antibody recognition of uninfected target cells is governed by antibody-specific requirements for the composition, branching, and spatial presentation of host-cell N-glycans. Of particular interest, whereas disruption of SLC35A2 or MGAT2 increased intrinsic susceptibility to HIV-1 infection, loss of MGAT5 attenuated trogocytosis-associated infection enhancement without altering baseline susceptibility. MGAT5-dependent N-glycan branching may thus act as an upstream determinant of antibody-guided membrane transfer, controlling the extent to which target cells undergo functional reprogramming by acquiring membrane-associated proteins.

These observations carry direct implications for HIV-1 pathogenesis and reservoir biology. By showing that, for a subset of monoclonal antibodies, MGAT5-dependent glycan recognition is required not only for antibody binding and membrane transfer but also for the resulting enhancement of infection and chemotactic responsiveness, this work strengthens the concept that antibody-induced trogocytosis constitutes a bona fide, glycan-gated pathway by which resting CD4 T cells can be rendered permissive for HIV-1 replication independent of classical activation signals (28). Given that resting CD4 T cells are the principal compartment harboring the latent reservoir (29), and that trogocytosis of chemokine receptors and CD4-enriched membrane patches can alter both infectability and migratory behavior, MGAT5-dependent recognition may represent a previously unappreciated host-antibody axis contributing to reservoir seeding, maintenance, or anatomical redistribution *in vivo*. This raises the possibility that naturally arising autoantibodies or therapeutically administered bNAbs with trogocytosis-inducing activity could have dual, context-dependent effects, restricting virus through canonical antiviral functions while simultaneously facilitating localized infection enhancement through this glycan-dependent mechanism. The trogocytic potential of anti-HIV bNAbs should thus be considered in vaccine design and in the clinical use of antibodies for prevention or treatment.

Several important questions remain to be addressed. Defining the molecular determinants of antibody recognition, including the precise glycan structures involved and the relative contributions of direct Fab-glycan interactions and MGAT5-dependent organization of cell surface glycoproteins, will require complementary glycoproteomic and structural analyses. Beyond the molecular level, an important next step will be to establish the physiological relevance of this pathway *in vivo*, particularly in anatomically and functionally distinct immune-cell populations that may display heterogeneous glycosylation profiles. It will also be of interest to determine how the susceptibility of target cells to antibody-induced trogocytosis is shaped by chronic immune activation, antiretroviral therapy, and the inflammatory milieu associated with HIV-1 infection. Given the increasingly recognized role of trogocytosis in intercellular communication (30, 31), the biological consequences of this antibody-mediated membrane exchange may extend beyond viral susceptibility to broader aspects of immune-cell function, migration, and tissue organization. To explore the potential contribution of this pathway to HIV-1 persistence, ongoing studies are investigating whether the trogocytosis-enhancing capacity of sera from PLWH is associated with reservoir size and proviral integrity. Ultimately, establishing the *in vivo* relevance of host-cell glycan recognition by antiviral antibodies may inform the selection and engineering of next-generation bNAbs for HIV-1 prevention, treatment, and cure strategies. Determining whether protective antiviral activities can be functionally separated from host-cell recognition and trogocytosis-inducing activity may provide an additional framework for evaluating and optimizing therapeutic antibodies.

## Materials and Methods

### Haploid genetic screen

A haploid genetic screen was performed using human HAP1 cells essentially as previously described (16). Briefly, HAP1 cells were mutagenized using a retroviral gene-trap to generate a genome-wide loss-of-function library. Mutagenized cells were stained for surface-bound PGT151, and populations exhibiting high or low antibody binding were isolated by FACS. Genomic DNA was extracted from sorted populations, and gene-trap insertion sites were amplified and identified by deep sequencing. Genes significantly enriched for insertions considered disruptive (i.e., in sense orientation) in either population were identified by comparative analysis using a two-sided Fisher’s exact test with Benjamini–Hochberg FDR correction.

### Isolation of primary human CD4 cells and monocytes from blood

Primary CD4 T cells and monocytes were obtained from heparin-treated peripheral blood collected from healthy donors using leukocyte reduction system chambers, following approval by the Ethics Committee of the Medical Faculty at LMU Munich (Project No. 17–202 UE). Peripheral blood cells were diluted with phosphate-buffered saline (PBS; Thermo Fisher Scientific #14190169), and CD4 T cells were subsequently enriched using the EasySep™ Human CD4⁺ T Cell Enrichment Kit (STEMCELL Technologies #15062) in accordance with the manufacturer’s instructions. Monocytes were isolated with the Pan Monocyte Isolation Kit (Miltenyi Biotec #130-096-537), following the manufacturer’s instructions. Isolated resting CD4 T cells were cultured in RPMI 1640 GlutaMAX medium (Thermo Fisher Scientific #12027599) supplemented with 10% (v/v) fetal bovine serum (Sigma-Aldrich #F7524) and penicillin–streptomycin (Thermo Fisher Scientific #10378016) in the presence of IL-7 and IL-15 (2 ng/ml, Thermo Fisher Scientific # 200-07 and #200-15). For T cell activation, CD4 T cells were stimulated with monoclonal anti-human CD3/CD28–conjugated Dynabeads® (Thermo Fisher Scientific #11131D) in the presence of IL-2 (50 IU/mL; Miltenyi Biotec #130-097-745).

### Differentiation of monocyte-derived cells

CD14-positive monocytes were cultured in RPMI 1640 GlutaMax supplemented with 10% FBS and differentiated using specific cytokine cocktails. For monocyte-derived macrophages (MDMs), 100 ng/mL M-CSF (Thermo Fisher Scientific #300-25) was added. Monocyte-derived dendritic cells (mo-DCs) were generated with 250 IU/mL IL-4 (Thermo Fisher Scientific #200-04) and 800 IU/mL GM-CSF (Thermo Fisher Scientific #300-03), while monocyte-derived Langerhans cells (mo-LCs) were differentiated in the presence of 10 ng/mL human TGF-β1 (Thermo Fisher Scientific #100-21) and 1500 IU/mL GM-CSF. Cells were maintained in complete culture medium for one week, with medium replenished twice per week.

### Knockout generation in primary CD4 T cells and monocytes

Using our established workflow (32), freshly isolated CD4 T cells (2 × 10⁶ cells per condition) were washed once with phosphate-buffered saline (PBS) and resuspended in 20 μL of P3 buffer (Lonza #V4SP-3096). In parallel, synthetic single-guide RNAs (sgRNAs; Synthego) were pre-incubated with recombinant Alt-R™ S. p. Cas9 Nuclease V3 (Integrated DNA Technologies #1081059) at room temperature for 15 min at a molar ratio of 1:2.5 (40 pmol Cas9 protein per 100 pmol sgRNA) to assemble CRISPR–Cas9 ribonucleoprotein (RNP) complexes. The resulting Cas9-sgRNA complexes were diluted in PBS to a final RNP concentration of 20 μM.

To efficiently knock out individual target genes, a combination of three sgRNAs was used. For nucleofection, 2 μL of each RNP complex was combined with the cell suspension and transferred into a 16-well nucleocuvette of the 4D-Nucleofector™ System (Lonza). Cells were electroporated using the EH-100 program for CD4 T cells and the CM-137 program for monocytes. Immediately thereafter, 100 μL of pre-warmed RPMI 1640 medium without supplements was added to each well, and cells were allowed to recover for 10 min at 37 °C before being transferred to complete RPMI medium supplemented with 10% (v/v) fetal bovine serum (FBS) with indicated cytokines. The sgRNA sequences used in this study are listed in Table S2.

### Cell lines

293T cells (DSMZ; ACC 635) were cultivated using DMEM GlutaMAX (Thermo Fisher Scientific #12077549) supplemented with 10% (v/v) ultra-low IgG FBS (Thermo Fisher Scientific #16250078) and Penicillin-Streptomycin.

### Plasmids

The pCD32B-GFP, H2B-GFP, pCD32B-T2A-BFP, and pcDNA3.1 expression vectors were used in this study (11). Plasmids were introduced into cells by transient transfection. For production of X4-tropic HIV-1, the full-length infectious molecular clone NLENG1-IRES (33), based on the NL4-3 backbone and encoding a GFP reporter, was used.

### Co-culture between 293T cells and primary CD4 T cells

On day 1, 300 ng of the indicated expression plasmids were combined with 1 μL of linear polyethylenimine (L-PEI; stock concentration 1 μg/μL; Polysciences, Inc.) in 100 μL of DMEM without supplements. The DNA-PEI mixture was incubated for 20 min at room temperature, then added to 293T cells at approximately 50% confluency in a 24-well plate and incubated overnight. On day 2, transfected 293T cells were reseeded at a density of 1 × 10⁵ cells per well into a 96-well flat-bottom plate and incubated overnight. On day 3, freshly isolated CD4 T cells were labeled with CellTrace™ Violet (Thermo Fisher Scientific #C34557) and added to the 293T cells at a density of 2.5 × 10⁵ cells per well. Flow cytometric analysis was performed after 24 h of co-culture.

### HIV-1 bNAb/serum binding assay

After a single PBS wash, CD4 T cells or myeloid cells were incubated with Human BD Fc Block™ (BD Biosciences #564220) for 20 min to prevent nonspecific Fc receptor-mediated binding. After removal of the supernatant, cells were incubated with 50 μL of selected human sera, bNAbs (10 μg/mL), Alemtuzumab (0.01 μg/mL), or human IgG control. Unbound primary antibodies were subsequently removed by washing twice with FACS buffer. Cells were then stained with an APC-conjugated F(ab’)_2_ fragment goat anti-human IgG secondary antibody specific for the Fcγ fragment (Jackson ImmunoResearch #109-136-170) before flow cytometric analysis.

### Flow cytometry and antibodies

For surface marker staining, 5 × 10⁵ CD4 T cells were transferred into 96-well V-bottom plates and washed once with PBS. Following the wash, cells were resuspended in 50 μL of antibody staining solution containing each antibody at a 1:400 dilution and incubated for 15 min at 4 °C. Cells were subsequently washed twice with FACS buffer prior to flow cytometric analysis with the BD FACS Lyric (Becton, Dickinson and Company; BD) and using FlowJo software (BD). The following human-specific antibodies were used: anti-CD3 (BioLegend #317306 or BD Biosciences #570820), anti-CD4 (BioLegend #300532), anti-CD25 (BioLegend #302606), anti-CD32 (BioLegend #303206), anti-CD44 (BD Biosciences #560533), and anti-CD95 (BD Biosciences #558814).

### Lectin staining

Lectin staining was performed to assess cell-surface glycan composition, as previously described with minor modifications (34, 35). Briefly, CD4 T cells subjected to gene knockout or inhibitor treatment were washed once with PBS and incubated with fluorescein or biotin-conjugated lectins, including concanavalin A (ConA, Thermo Fisher Scientific #C21421), Galanthus nivalis lectin (GNL, Vector Laboratories #B-1245-2), Narcissus pseudonarcissus lectin (NPL, Vector Laboratories #B-1375-2), wheat germ agglutinin (WGA, Vector Laboratories #B-1025S-5), and Ricinus communis agglutinin I (RCA-I, Thermo Fisher Scientific #L32477) for 15 mins at 4 °C in the dark. Biotin-conjugated lectins were then stained with APC-conjugated Streptavidin (Miltenyi Biotec #130-106-792) for 5 mins. Following incubation, cells were washed once with FACS buffer to remove unbound lectin, then fixed with 4% (v/v) PFA for 10 mins. Lectin binding was subsequently analyzed by flow cytometry, and samples were further examined by mean fluorescence intensity (MFI).

### CellTrace CFSE staining

The CellTrace™ CFSE Cell Proliferation Kit (Thermo Fisher Scientific, Cat. No. C34554) was used to fluorescently label viable cells according to the manufacturer’s instructions. Briefly, cells were resuspended in protein-free medium and incubated with the 5 µM CFSE staining solution for 20 min at room temperature with gentle agitation. After staining, excess dye was quenched by adding complete medium, and cells were washed prior to subsequent assays. CFSE dye covalently binds to intracellular amines and provides a stable, long-retained fluorescent signal (492/517nm Excitation/Emission, FITC channel), suitable for flow cytometry or imaging analyses.

### Confocal microscopy and image analysis

For confocal microscopy-based analysis of PGT151 binding, activated CD4 T cells were incubated with the fluorophore-conjugated antibody against CD4 (BioLegend #300532), together with PGT151 for 10 min at 4 °C. Cells were then incubated with an APC-conjugated anti-human IgG secondary antibody for an additional 15 min at 4 °C, followed by two washes with PBS. Cells were subsequently fixed with 4% (v/v) paraformaldehyde (PFA) at room temperature for 10 min and mounted using ProLong Diamond Antifade Mountant (Thermo Fisher Scientific #P36965). Three-dimensional image stacks were acquired using a spinning disk confocal microscope (CSU-W1, Nikon). Image visualization and rendering were performed using Nikon software.

### HIV-1 production

To generate sucrose cushion-purified HIV-1 stocks, 293T cells were seeded at a density of 8 × 10⁶ cells in 15-cm culture dishes. After 24 h, cells were transfected with 37.5 μg of HIV-1 plasmid DNA and 112.5 μL of L-PEI (stock concentration 1 μg/μL) diluted in additive-free DMEM. The DNA-PEI mixture was incubated for 20 min at room temperature prior to being added dropwise to the cells. Forty-eight hours post-transfection, cell culture supernatants were collected, and viral particles were purified by centrifugation through a 25% (w/v) sucrose cushion.

### HIV-1 infection assay

The infectious titers of individual virus stocks were determined using activated CD4 T cells, with virus-encoded GFP expression quantified by flow cytometry to assess productive infection. Cells were infected at a multiplicity of infection (MOI) of 0.02 using spinoculation (650 × g for 2.5 h at 30 °C). Three days post-infection, cells were washed once with PBS, stained with Zombie NIR™ Fixable Viability Kit (BioLegend #423106), and fixed with 4% (v/v) paraformaldehyde (PFA) for 1.5 h. Cells were subsequently washed and resuspended in FACS buffer, and the frequency of GFP-positive cells was determined by flow cytometric analysis. Efavirenz (Sigma-Aldrich #SML0536) was added to the cells as a control 5 min prior to HIV-1 challenge at a final concentration of 1 μM.

### Epitope classification

HIV-1 epitopes were classified according to the epitope annotations provided by the Los Alamos National Laboratory (LANL) HIV Sequence Database.

### Statistical analysis

All data were analyzed using GraphPad Prism (version 10.2.2 or later). N represents the number of independent donors for experiments performed with primary cells.

## Funding

This work was supported by the German Center for Infection Research (DZIF; TTU 04.820 – HIV reservoir to OTF, OTK, and MM) and by the Deutsche Forschungsgemeinschaft (DFG, German Research Foundation) via Germany’s Excellence Strategy (EXC 3018/1 – 533587280 (SynthImmune, OTF) and EXC 3113/1 – 533767322 (NUCLEATE, OTK)). Horizon Europe funding (ERC-StG 804281–SOLID). The funders had no role in study design, data collection and analysis, decision to publish, or preparation of the manuscript.

## Acknowledgments

We acknowledge the use of ChatGPT (OpenAI GPT-4o or later) and Grammarly for assistance with language refinement. All scientific content, interpretations, and conclusions are the sole responsibility of the authors.

## Author contributions

Conceptualization: OTK, OTF, HHY; Methodology: SA, BM, HGK, VW, ML; Investigation: HHY, EF, DP; LL, VCJH; Data analysis: HHY, EF; Resources: RW, AH, HRC, MG, LJ; Writing - Original Draft: HHY, OTF; Writing - Review & Editing: HHY, OTF, BM, MM, MA, LJ, MG; Supervision: OTK, OTF, LJ, HMB, MM, MA; Project administration: OTF, OTK; Funding acquisition: OTK, OTF

## Declaration of Interests

The authors declare no competing interests.

---

**Fig. S1.**
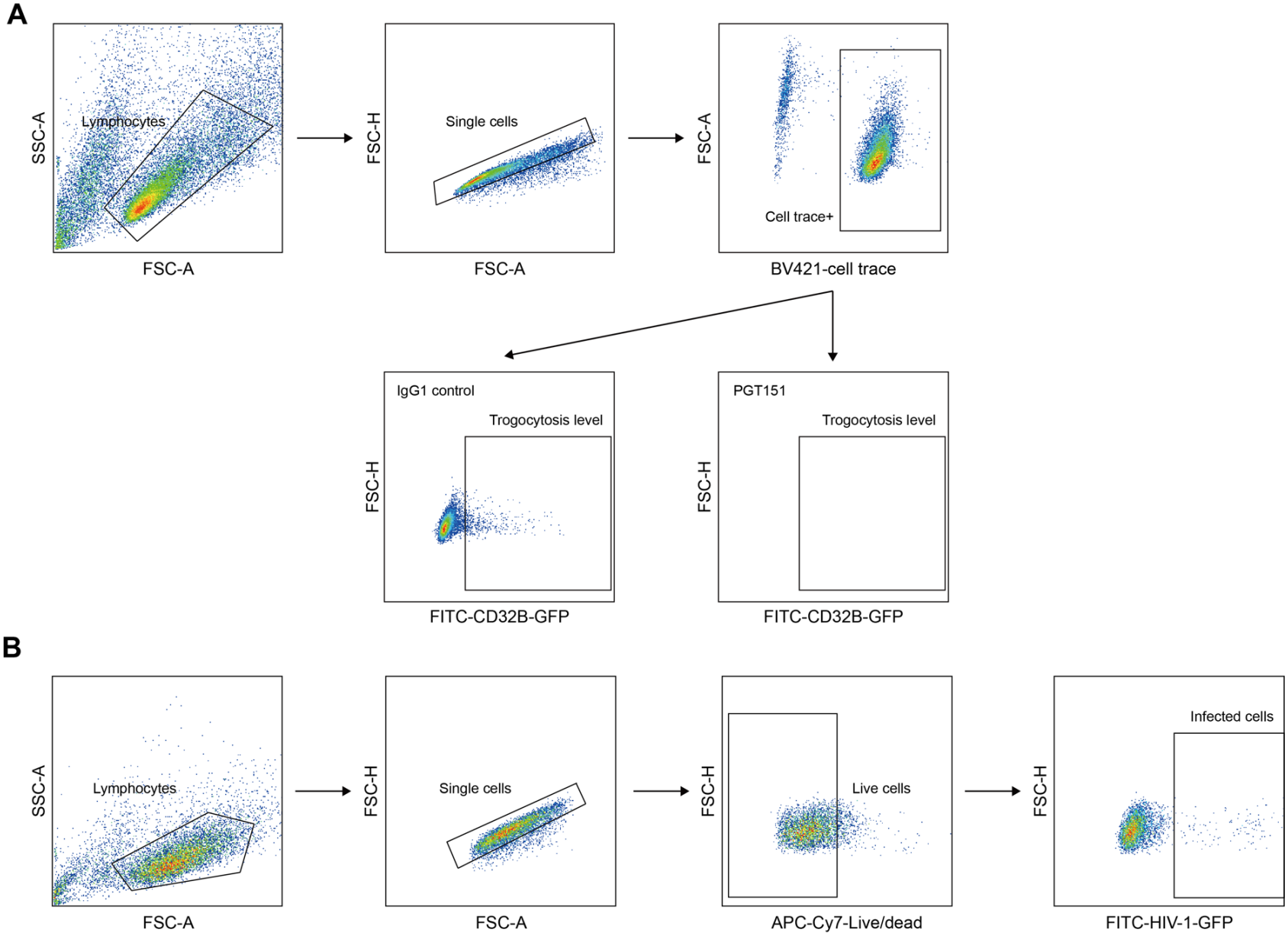
The gating strategy of the trogocytosis (A) and infection (B) assays.

**Fig. S2.**
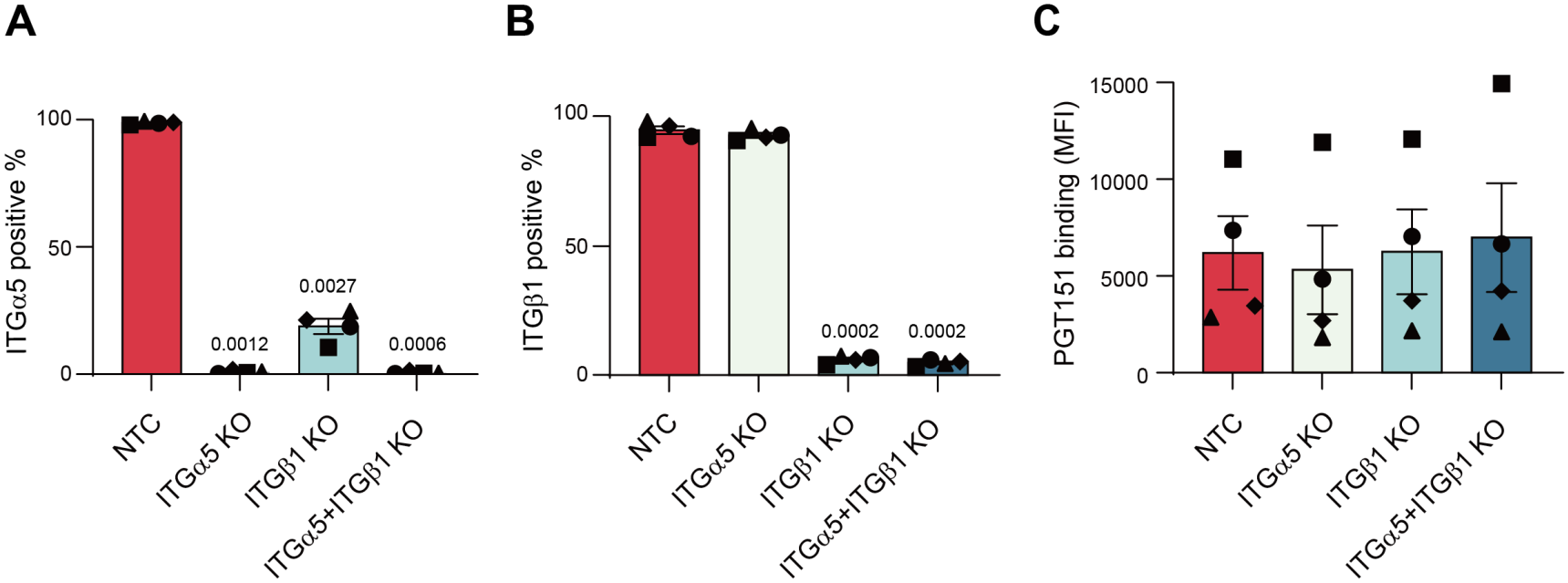
Genetic knockout of integrins does not affect PGT151 surface binding. (A) Knockout efficiency of *ITGA5* and (B) *ITGB1* at 7 days post-knockout. Data are presented as mean ± SEM; n = 4 independent donors. Individual symbols represent different donors. Individual symbols represent different donors. P-values between the NTC and KO groups were calculated using a paired ratio t-test. (C) PGT151 surface binding levels in non-targeting control (NTC) and knockout cells. Data are presented as mean ± SEM; n = 4 independent donors. Individual symbols represent different donors. NTC: non-targeting control; MFI: mean fluorescent intensity.

**Fig. S3.**
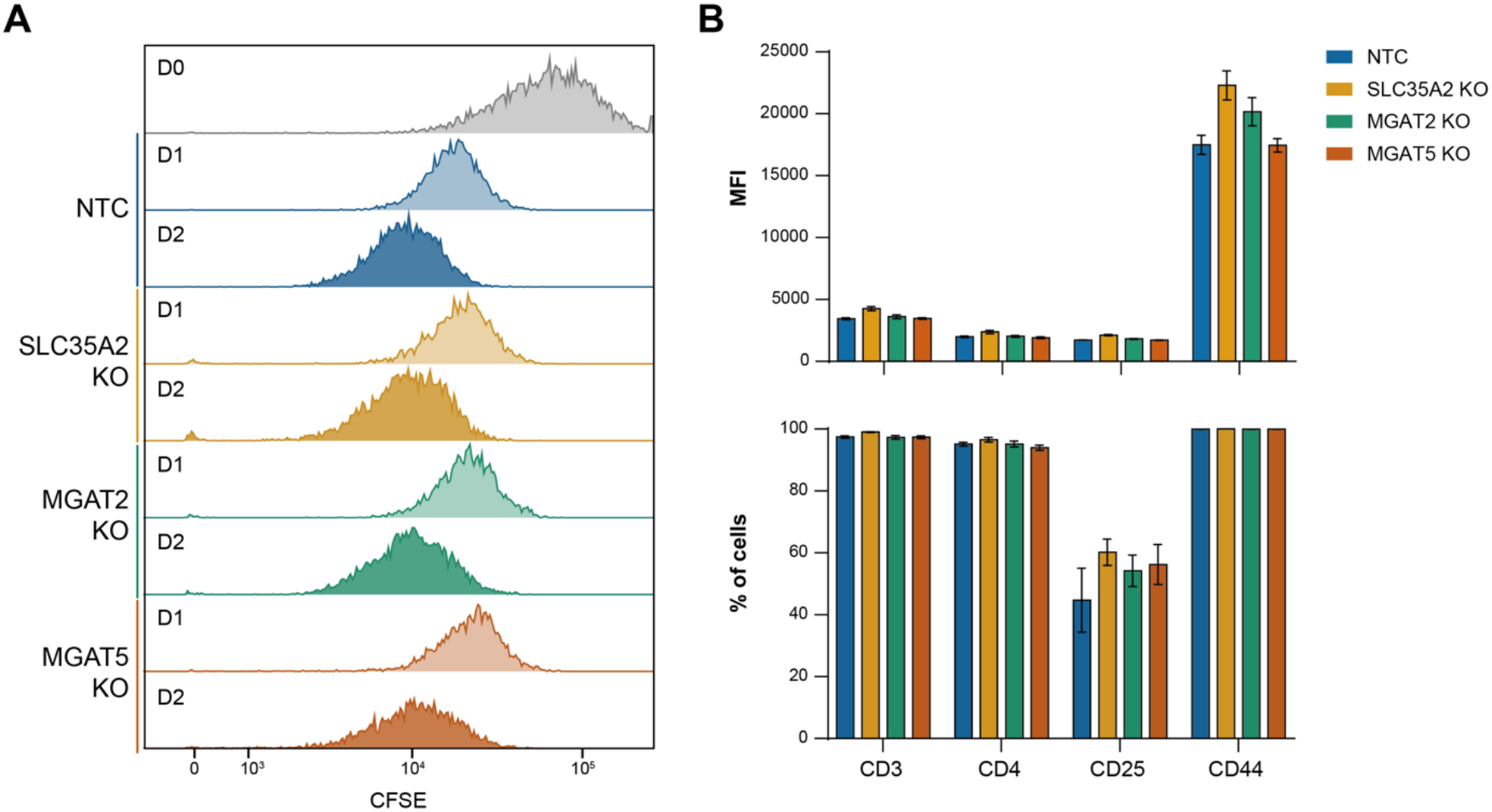
N-glycosylation gene knockout does not affect CD4 T cell properties. (A) CFSE and (B) surface marker staining of NTC and gene KO CD4 T cells. Data are presented as mean ± SEM; n = 3 independent donors. CFSE assays were performed using cells from three donors, and one donor is shown as a representative example. MFI, mean fluorescence intensity.

**Fig. S4.**
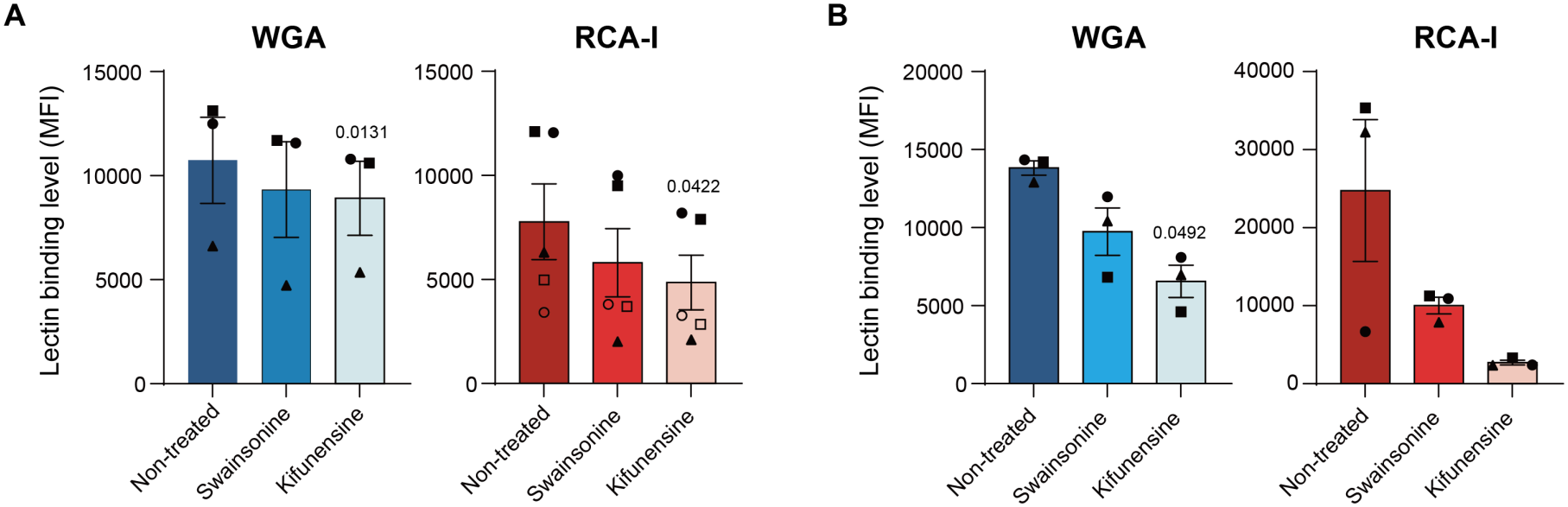
Lectin WGA and RCA-I staining analysis of inhibitor-treated CD4 T cells. Cell surface staining of (A) resting and (B) activated CD4 T cells following inhibitor treatment. Data are presented as mean ± SEM; n = 5 or 3 independent donors. Individual symbols represent distinct donors. P values between non-treated and treated groups were calculated using a paired-ratio t-test. MFI: mean fluorescent intensity.

**Fig. S5.**
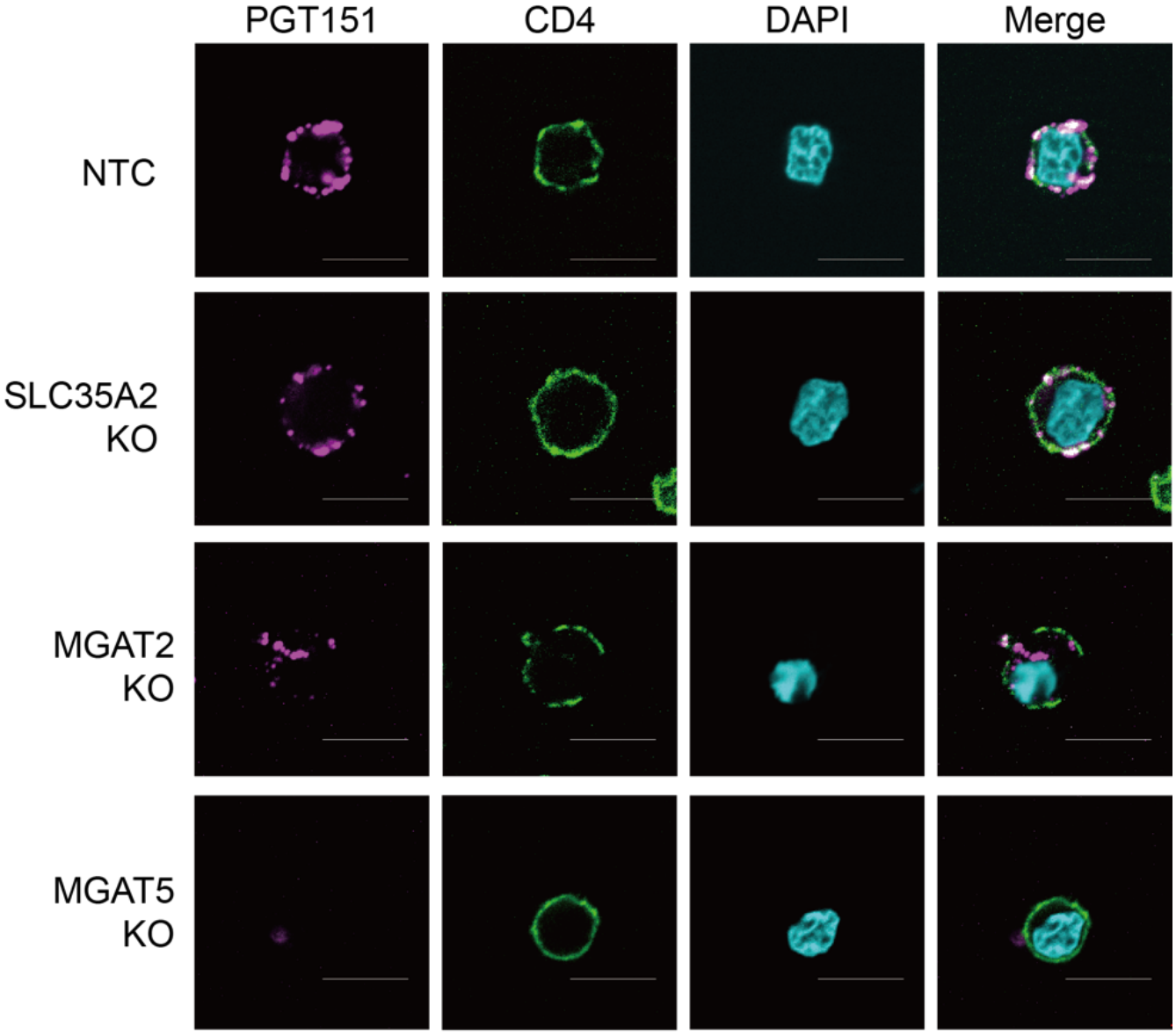
Confocal microscopy images of NTC and single KO cells. Scale bars: 5 μm. NTC: non-targeting control; MFI: mean fluorescent intensity.

**Fig. S6.**
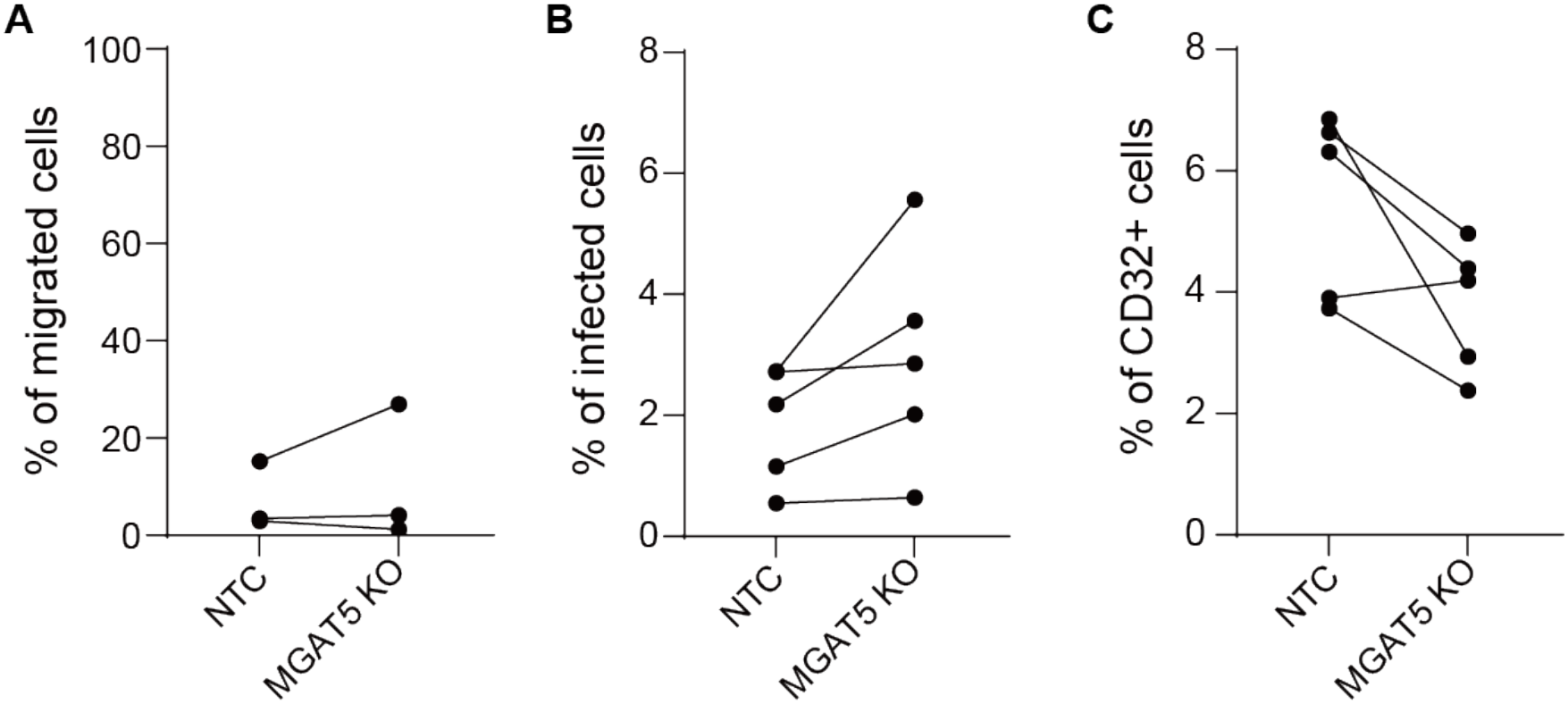
Impact of MGAT5 knockout on HIV-1 susceptibility and the functional consequences of trogocytosis. (A) Chemotactic migration of NTC and *MGAT5* KO CD4 T cells toward CCL5 following co-culture with HEK293T cells co-expressing H2B and CCR5. Individual symbols represent different donors, and connecting lines indicate paired donor samples. (B) Susceptibility of primary activated CD4 T cells to HIV-1 infection following knockout of *MGAT5*. (C) Percentage of CD32-positive NTC and *MGAT5* KO resting CD4 T cells following trogocytosis and prior to HIV-1 infection.

## Notes

### Competing Interest Statement

The authors have declared no competing interest.

### Summary of Updates

The Figures were replaced, because the quality was too bad in the former version.

